# Climate change leads to disruptions in potential connectivity with minimal climate refugia for *Desmophyllum pertusum* in the Northwest Atlantic Ocean

**DOI:** 10.64898/2026.12.10.773099

**Authors:** Graeme Guy, Anna Metaxas, Martha Nizinski, Zeliang Wang

## Abstract

Climate change will cause loss of suitable habitat for many marine species, resulting in local extinctions, removal of subpopulations and disruption of population connectivity. However, species ranges can also expand with previously unsuitable habitat becoming suitable. For sessile benthic invertebrates, larval dispersal provides the main mechanism for habitat and population connectivity. Biophysical modelling of larval dispersal can be used to quantify dispersal pathways and elucidate potential connections between populations, and when combined with graph theory analyses can evaluate their importance to the stability of the entire network. We use a predictive habitat suitability model for 2081-2100 to simulate habitat loss for the deep-water coral *Desmophyllum pertusum* over its range in the Northwest Atlantic Ocean. After removing habitat areas predicted to become unsuitable, we simulated larval dispersal for *D. pertusum* using a high-resolution ocean circulation model. Then, using present-day and future habitat suitability models, we identified areas which could potentially act as climate refugia for *D. pertusum* in the NW Atlantic, and simulate larval dispersal in reverse to identify potential larval sources for these refugia. Habitat loss was greater in the Gulf of Mexico (GOM) and Southeast United States (SEUS) than in the northern regions of the domain. Bi-directional larval transport between the SEUS and the Northern Domain, and migration from the GOM to the SEUS ceased after 20% and 60% habitat loss, respectively. Strong local retention and connections in the Northern Domain remained throughout the habitat loss simulation, suggesting these populations may be more likely to persist in the face of climate change compared with GOM and SEUS. Potential climate change refugia were numerous in the Northern Domain, extending further north than current *D. pertusum* records. However, our analyses suggest that larval connectivity to these refugia is unlikely under our modelling parameters. Our results highlight the potential for drastic changes to connectivity in a deep-sea species due to habitat loss, and the importance of considering larval dispersal when assessing the potential for species to colonize newly available habitat.

## Introduction

Climate change is unambiguous and is causing increased ocean temperatures, ocean acidification, and deoxygenation which have significant impacts on marine life, from phytoplankton to fish to marine mammals (Beaugrand 2009; Poloczanska et al. 2013; Zheng and Cao 2014; Pinsky et al. 2019). Climate-related changes in the ocean vary with geographic location, latitude, and depth, but extend throughout the water column from the surface to the deep ocean (Brito-Morales et al., 2020; Sweetman et al., 2017). The severity of impacts on organisms will depend on their ability to adapt to new conditions, whether through range shifts to new habitat, or organismal adaptation to more extreme conditions in situ (Burrows et al., 2011; Gunderson & Stillman, 2015; Poloczanska et al., 2013). Range shifts result from expansion into areas that were previously unfavourable and will relate to an organism’s traits of dispersal and recruitment (Sunday et al., 2012).

The Northwest Atlantic Ocean is considered a climate change hotspot and associated impacts are expected to be significant on numerous species including fishes and invertebrates (Hiddink et al., 2014; Morato et al., 2020; Stanley et al., 2018). For marine benthic invertebrates, a response to climate-driven oceanographic changes is challenging because of their limited motility as adults (Hiddink et al., 2014). Benthic invertebrates predominantly rely on larval dispersal to colonize new habitats which is grossly determined by local current regimes (Pineda et al., 2007). This can lead to local extinctions at the contracting edge of habitat ranges (Wiens, 2016).

For the structure forming deep-water coral *Desmophyllum pertusum*, suitable habitat in the North Atlantic Ocean is predicted to decrease by 79% by 2081-2100 under RCP 8.5 or business-as-usual scenario (Morato et al., 2020). *Desmophyllum pertusum* is currently found at temperatures ranging from 4 to14°C, depths from 200 meters to over 1,000 meters, and areas of moderate current velocities (Brooke & Ross, 2014; Kenchington et al., 2017; Pires et al., 2014; Ross et al., 2015; Sundahl et al., 2020; Tong et al., 2022). The pronounced reduction in suitable habitat for *D. pertusum* is primarily linked to increasing ocean temperatures above its thermal maximum. However, the projected decrease in suitable habitat is not uniform throughout the North Atlantic Ocean, being greater at low latitude areas than high latitude areas; some expansion of suitable habitat further north is predicted. As temperatures increase, areas such as the Davis Strait and Labrador Sea, as well as areas deeper on the continental slope, are predicted to become more suitable than in present day (Morato et al., 2020).

For newly available suitable habitat to provide refuge for *D. pertusum* from changing ocean conditions, larval connections from existing populations must be present. Increasing temperature can also affect life-history traits, such as rates of larval development, and may influence spawning times (Strömberg & Larsson, 2017). The warming of the deep ocean may therefore lead to increases in metabolic rate and increases in larval development rates. Increases in metabolic and development rates can lead to decreases in Pelagic Larval Duration (PLD), potentially limiting the dispersal potential of larvae (Larsson et al., 2014; O’Connor et al., 2007; Strömberg & Larsson, 2017) and ability to colonize new habitats.

By integrating biological processes, such as spawning season, larval development, mortality, and behavior, with physical factors such as ocean currents, temperature, and salinity, biophysical models can predict patterns in larval dispersal and thus potential connectivity (Assis et al., 2021; Cardona et al., 2016; Connolly & Baird, 2010). Using these predictions, graph theory can be used to create network models that represent real world metapopulations and quantify the importance of nodes and connections within the network (Cecino & Treml, 2021). Predictive habitat suitability models combined with network models can be used to assess changes to potential network connectivity after habitat loss.

In this study, we simulate the sequential elimination of *D. pertusum* populations (i.e. nodes) in the NW Atlantic ocean (from the Gulf of Mexico to the Laurentian Channel), based on predicted major declines in suitable habitat for 2081-2100 under RCP 8.5 (Morato et al., 2020). After removing populations in areas of degraded habitat, we conducted larval dispersal simulations to determine effects of removal on present day dispersal pathways and connections. Using graph theory, we also determine the effects on connectivity metrics, such as out-degree, in-degree, local retention, self-recruitment, and PageRank. Lastly, we identify areas of current suitable habitat (1950-2000) which overlap with areas of predicted future suitable habitat (2081-2100), to detect potential climate refugia for *D. pertusum*. Using biophysical modelling to simulate reverse larval dispersal from these climate refugia, we identify potential source locations of larvae, and determined whether connections between existing populations and newly identified climate refugia are possible. Such knowledge is critical to understanding how metapopulation connectivity will be affected by climate change, and when assessing the potential for a species to colonize new habitat predicted to become suitable in a changing ocean.

## Methods

### Data collection

We assembled presence records of *D. pertusum* from several sources including video surveys by Remotely Operated Vehicle (ROV) on the NOAA ship *Okeanos Explorer* during the research cruise EX1905 (2019), ROV video and trawl surveys performed by Fisheries and Oceans, Canada (DFO) on the *CCGS Hudson* (2003-2018), NOAA’s Deep-Sea Coral Data Portal (1968-2019), and Martha Nizinski (NOAA, ROV video and towed-camera imagery 2012-2017) (for details see Guy et al., 2025 Supplementary table A1). We used 3780, highly clustered, observations of individual colonies of *D. pertusum*, which we aggregated over a 0.1 x0.1 spatial grid, in turn assigning *D. pertusum* to 103 grid cells in the domain.

### Study Domain

The domain was the Northwest Atlantic, spanning from within the Gulf of Mexico in the southwest to the eastern Scotian Shelf at the northeast boundary (Figure 1). The region is dominated by two energetic western boundary currents in the North Atlantic Ocean - the Gulf Stream and Labrador Current, and an on-shelf current – the Nova Scotia Current. The warm northward travelling Gulf Stream exits the Gulf of Mexico and travels north along the shelf break before separating from the continental shelf near Cape Hatteras, North Carolina, and then advances eastwards towards the Grand Banks, forming complex meandering eddies (Bisagni et al., 2017; Rossby et al., 1985; Rossby & Benway, 2000; Seidov et al., 2019). The cold Labrador Current originates in high latitudes in the north and flows equatorward along the shelf break. A confluence zone between the Gulf Stream and the Labrador Current forms in the off-shelf region (Han et al., 2010) (Figure 1). The Nova Scotia Current originates in the Gulf of St. Lawrence and enters the Scotian Shelf through the Cabot Strait, flowing on the Scotia Shelf into the Gulf of Maine, where it forms a counterclockwise mean circulation (Townsend et al., 2006). The upper 800-1000 m in the Gulf of Mexico are dominated by the anticyclonic Loop Current (LC) which flows clockwise around the basin from the Yucatan Channel to the Florida Straits, with anticyclonic mean near-bottom circulation (DeHaan & Sturges, 2005).

**Figure 1.**
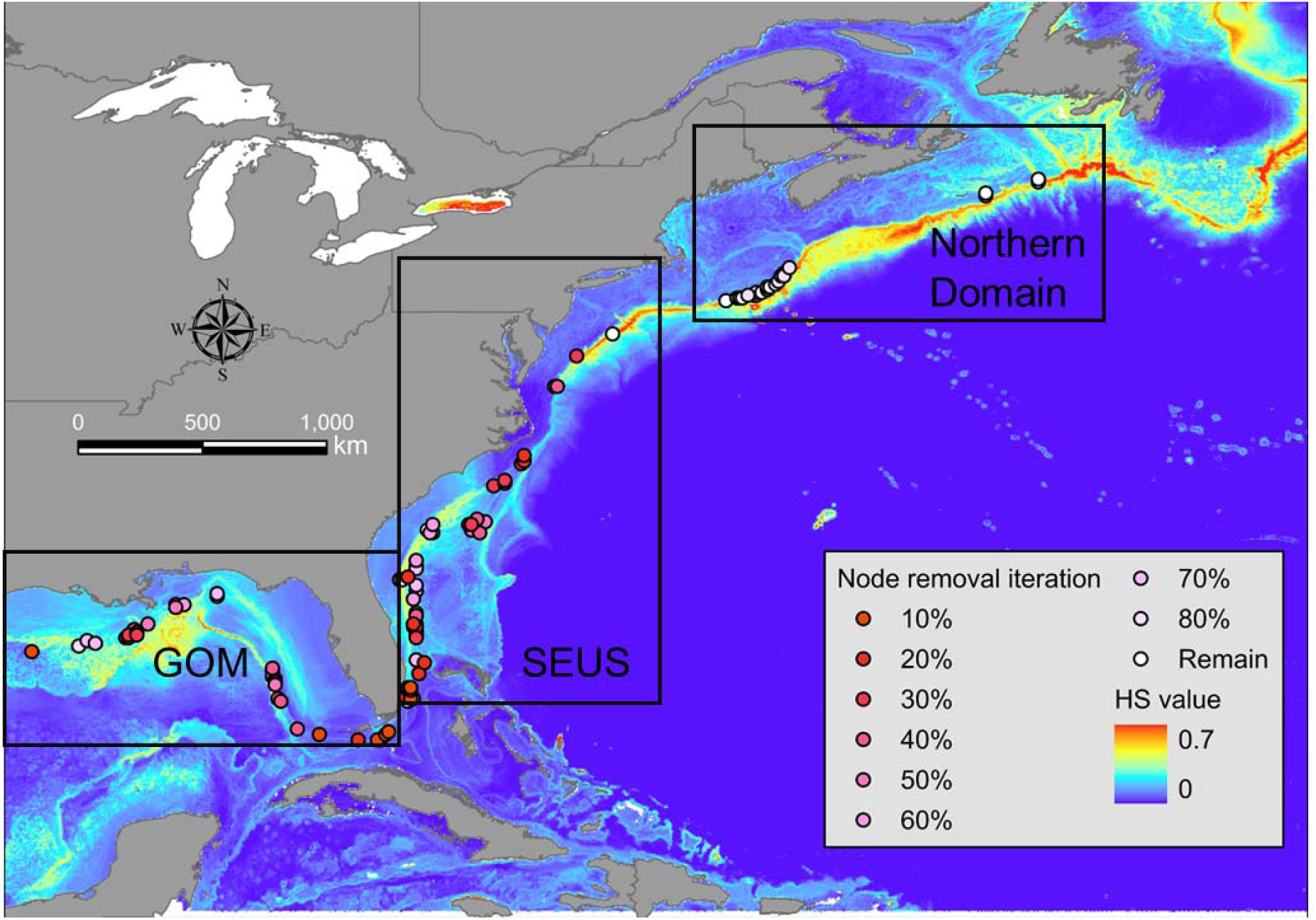
- Map of the domain included in the study with habitat suitability for 2081-2100 under RCP 8.5 or business as usual scenario from Morato et al. (2020). Points show source locations of *D. pertusum* from Guy et al., 2025 coloured based on which iteration they were removed. Darker reds were removed at earlier iterations than lighter reds and white points remained after 80% of nodes were removed. Black boxes identify the three regions in which the domain was divided for the graph theory analysis after each node-removal iteration.

### Dispersal Simulation

We extracted 3-D hydrodynamic currents of the North Atlantic Ocean from the eddy resolving BNAM (Bedford Institute of Oceanography North Atlantic Model), which is based on version 2.3 of NEMO (Nucleus for European Modelling of the Ocean), a framework for ocean modelling (https://www.nemo-ocean.eu/.). BNAM covers the entire North Atlantic Ocean, with grid sizes of 2.7 km (zonal direction) and 2.1 km (meridional direction) in the northernmost part of the domain and increases to a maximum of 9.17 km at the southern boundary of the domain. There are 50 vertical layers, varying in thickness from 1 m at the surface to 450 m at the seabed. BNAM currents have been ground-truthed and agree well with the surface currents derived from surface drifter data and bottom currents from current meter data (Z. Wang et al., 2018). Monthly-mean current data were extracted for 2005 -2018 from BNAM for the spatial domain bounded by the 60 -17 N parallels and 48 -95 W meridians.

We ran 3-D particle tracking simulations using OceanParcels v2.4.0 Lagrangian Framework (Delandmeter & van Sebille, 2019) on the ocean circulation data extracted from BNAM. Simulated particles were advected in the Parcels framework using the fourth order Runge-Kutta method. Each 0.1 x0.1 grid cell containing *D. pertusum* was seeded with particles at an equal spacing of 0.003 (see (Guy et al., 2025) for justification) which equalled 1156 particles per cell, for a total of 119,068 particles over the entire domain. We ran the model in forecast mode using monthly mean currents, and tracked particles released on the 1^st^ day of each month from January 2005 to December 2018 and condensed the monthly model outputs by averaging over 2005-2018 to produce mean long-term dispersal. We included random horizontal particle movement in the model to simulate ocean processes not resolved by the model, using a horizontal diffusivity constant, *K_h_*(cm^2^s^-1^), based on Okubo’s (1971) 4/3 power law relationship:

*K_h_* = 0.0103*l*^4/3^

with the scale of diffusion (*l*) depending on the spatial resolution of the ocean model (BNAM), which varies with latitude over the study domain (Guy et al., 2025; S. Wang et al., 2022). *K_h_* values were calculated for each grid cell, and varied from 25.9 m^2^s^-1^, in the north, to 91.9 m^2^s^-1^, in the south.

We included several biological parameters in the model, selected based on results from (Guy et al., 2025). Vertical swimming velocity was directed towards the surface during the pre-competency period and altered to bottom-probing behaviour once larvae reached competency. The pre-competency period was set to 30 days and velocity increased linearly from 0 mms^-1^ on day 0 to a maximum of 0.88 mms^-1^ at the end of the PLD (Strömberg & Larsson, 2017).

### Simulation of habitat loss, using sequential removal of populations (i.e. nodes in the network)

A habitat suitability (HS) model for *D. pertusum* in the North Atlantic from 2080-2100 at RCP 8.5 (business-as-usual scenario) (Morato et al. 2020) was used to determine the degree of HS at identified nodes (see Guy et al., 2025) during predicted future conditions. Morato et al. (2020) used an ensemble modelling approach, including maximum entropy modelling, generalized additive modelling, and random forest machine learning algorithms – all capable of dealing with presence-only data with pseudo absences. Environmental variables for future conditions were downloaded from the Earth System Grid Federation (ESGF) Peer-to-Peer enterprise system (https://aims2.llnl.gov/search). A detailed description of the HS model can be found in Morato et al. (2020).

The future habitat suitability output was overlaid on the 103 grid cells identified as source locations (Guy et al., 2025). To extract a single HS value for each 0.1 x0.1 source cell, we averaged HS values at all *D. pertusum* observation within each source cell. The nodes (cells) were then ranked from most suitable to least suitable during predicted future conditions. The least suitable nodes were systematically removed in 10% intervals starting with the least suitable 10%, which resulted in ∼10 nodes being removed at each iteration (Figure 1).

### Identifying connections among populations using network analysis

To estimate connectivity from the particle trajectories, we calculated probability matrices, (see details Guy et al., 2025). We defined connection probability as the number of particles which travel from source cell *j* to receiving cell *i*, divided by the number of particles released at source cell *j*. We calculated mean connection probability for the period of 2005-2018.

For the network analysis, the domain was divided into three separate geographic areas: the Gulf of Mexico (nodes #1-31), the South-east United States (nodes #32-81) and the northern domain (nodes #82-103) (Figure 1). After each node-removal iteration, we applied graph theory to quantify relationships between source and receiving cells, to calculate connectivity metrics and to detect communities of *D. pertusum* within the network. We selected 2 indices of self persistence (ability of a local population to persist independently of input from other populations within the network): local retention (LR) and self-recruitment (SR). We also included 3 measures of centrality (which identify the most important nodes within a network by evaluating their connection strength and the number of connections with other nodes): in-degree (ID), out-degree (OD), and PageRank (PR) (see Guy et al., 2025 Table 2).

Communities were detected using the Leiden algorithm which assigns individual nodes to communities based on the number of connections between those nodes (i.e. communities are groups of nodes which have a high number of connections between them) (Traag et al., 2019) (see Guy et al., 2025 for details). To assess the strength of the community divisions, we used the benefit function, *Q*, a measure of how confidently a graph can be separated into communities. Q ranges from 0 for a completely random graph to 1 for a graph with a high number of connections within communities and minimal connections between communities (Leicht & Newman, 2008).

### Identification of potential climate refugia, using reverse simulation of dispersal

The future habitat suitability output was combined with a present-day (1951-2000) habitat suitability output (Morato et al., 2020) to select locations that could potentially act as climate refugia. We used a 0.1 x0.1 grid overlain on both the present-day and future habitat suitability outputs to select locations where HS was predicted to be ≥ 0.3 in both timeframes. This identified 265 locations with habitat suitability ≥ 0.3 in present and future scenarios (Figure 2). We chose HS ≥ 0.3 as a trade off between representing suitable habitat and still including a suitable number of nodes in the analysis (i.e. using HS ≥ 0.4 resulted in only 4 possible locations).

**Figure 2.**
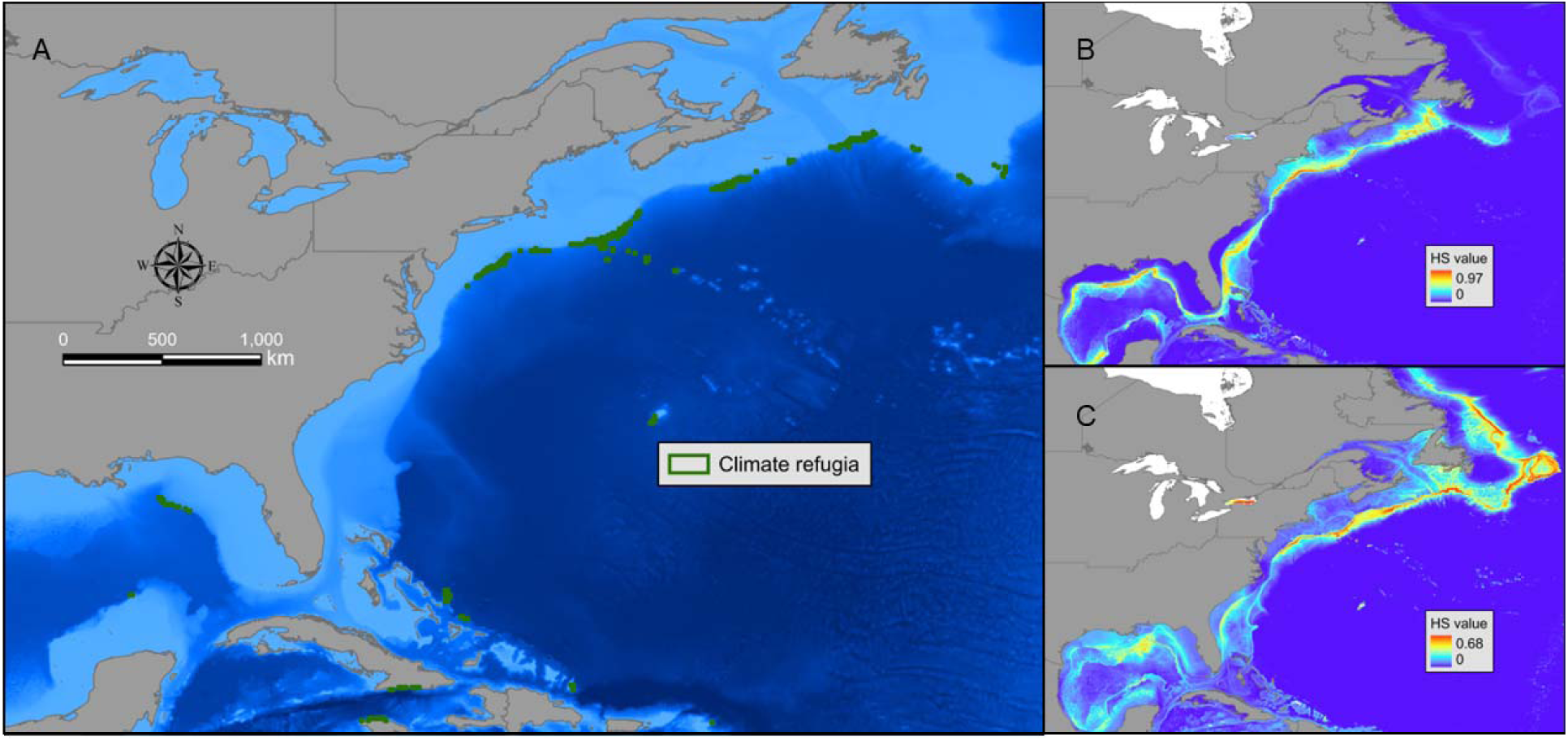
- **A** – climate refugia (265) identified as overlapping locations in both **B** - present-day (1951-2000) and **C** - future (2081-2100) habitat suitability for *D. pertusum* in the NW Atlantic (Morato et al. 2020) with values ≥ 0.3.

From each of the 265 locations, particles were released on the first day of each month (January-December) for a single, randomly chosen year (2010) and tracked in reverse for 60 days to identify potential source populations which could colonize climate refugia. Results from these 12 monthly model outputs were averaged to produce a single particle density distribution and average dispersal tracks for the year. The domain was expanded to the south to include 2 additional potential source populations off Puerto Rico.

Choosing locations suitable under both present and future conditions was deemed necessary as our ocean circulation data is for present day (2005-2018) and does not include predictions on future circulation conditions. Thus, we sought to identify locations which could be colonized through larval dispersal under present ocean circulation conditions and would remain viable for coral colony survival into the future.

## Results

Suitable habitat declined earlier in the Gulf of Mexico (GOM) and Southeast United States (SEUS) than the Northern Domain as indicated by node loss (Figure 1). Based on lack of suitable habitat, after removing 80% of the nodes from the network the number of nodes in the GOM decreased from 31 to 0, in the SEUS from 50 to 4, and the Northern Domain from 22 to 16 (Figure 1). In the Northern Domain, no nodes were lost for removals of up to 80% from the network.

### Connectivity under habitat loss

In the GOM, all connectivity metrics decreased to 0 after 80% of the nodes were removed. The decrease was linear for in- and out-degree, whereas local retention decreased sharply after 50% removal and self-recruitment after 70% removal after an initial increase at lower values (Figure 3 A, B).

**Figure 3.**
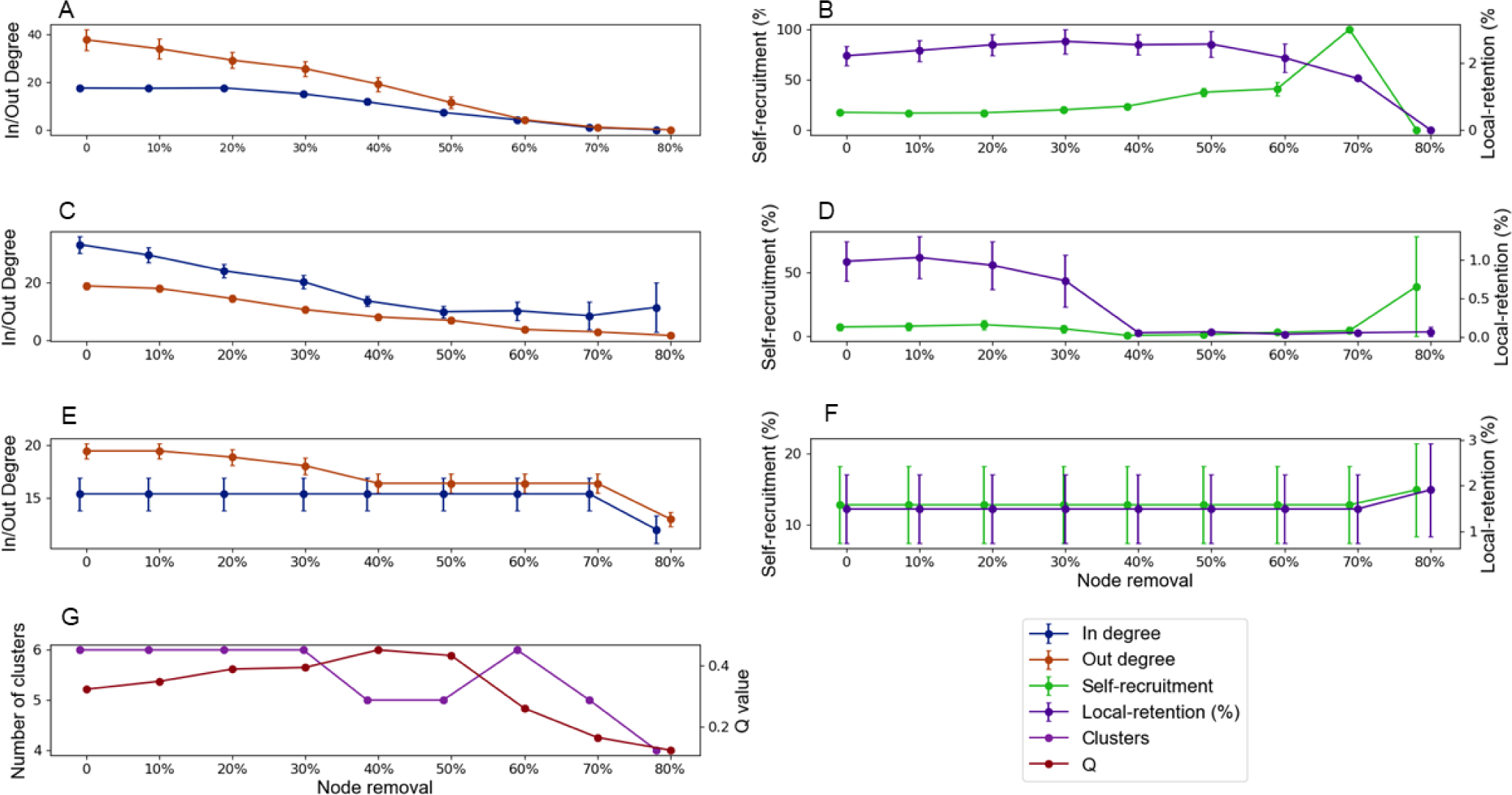
- In- and out-degree, self-recruitment (SR) and local retention (LR) for **A**/**B**–Gulf of Mexico, **C/D** – Southeast United States and **E/F** – Northern Domain after each node-removal iteration. Error bars represent standard error of the mean (SEM). **G** – Modularity (*Q*) values and the number of clusters identified after each node-removal iteration.

In SEUS, in- and out-degree decreased linearly from 33.1 and 18.4, respectively, to 11.5 and 1.75 after 80% node removal. Local retention increased initially, before falling sharply from 0.98% to 0.06% after 40% node removal. Self-recruitment decreased from 7.5% to 4.6% after 70% node removal and increased to 39% after 80% node removal (Figure 3 C, D).

In the Northern Domain, local retention, self-recruitment, and in-degree remained unchanged after 70% node removal and out-degree decreased from 19.5 to 16.4 between 10% and 40% node removal, after which it remained unchanged until 80% node removal. After 80% node removal, in and outdegree decreased from 15.4 and 16.4 to 12.1 and 13.1, respectively. Self-recruitment and local retention increased from 12.8% and 1.5% to 14.8% and 1.9%, respectively (Figure 3 E, F).

PageRank values at Norfolk Canyon (node #79 and #80) increased initially as nodes were removed from the network, before being lost at 40% node removal. Subsequently, the dominant node was identified further to the north at Middle Toms Canyon, the PR values of which increased as nodes were being removed (Figure 4). Most nodes in the network had low PR scores which remained low as nodes were removed.

**Figure 4.**
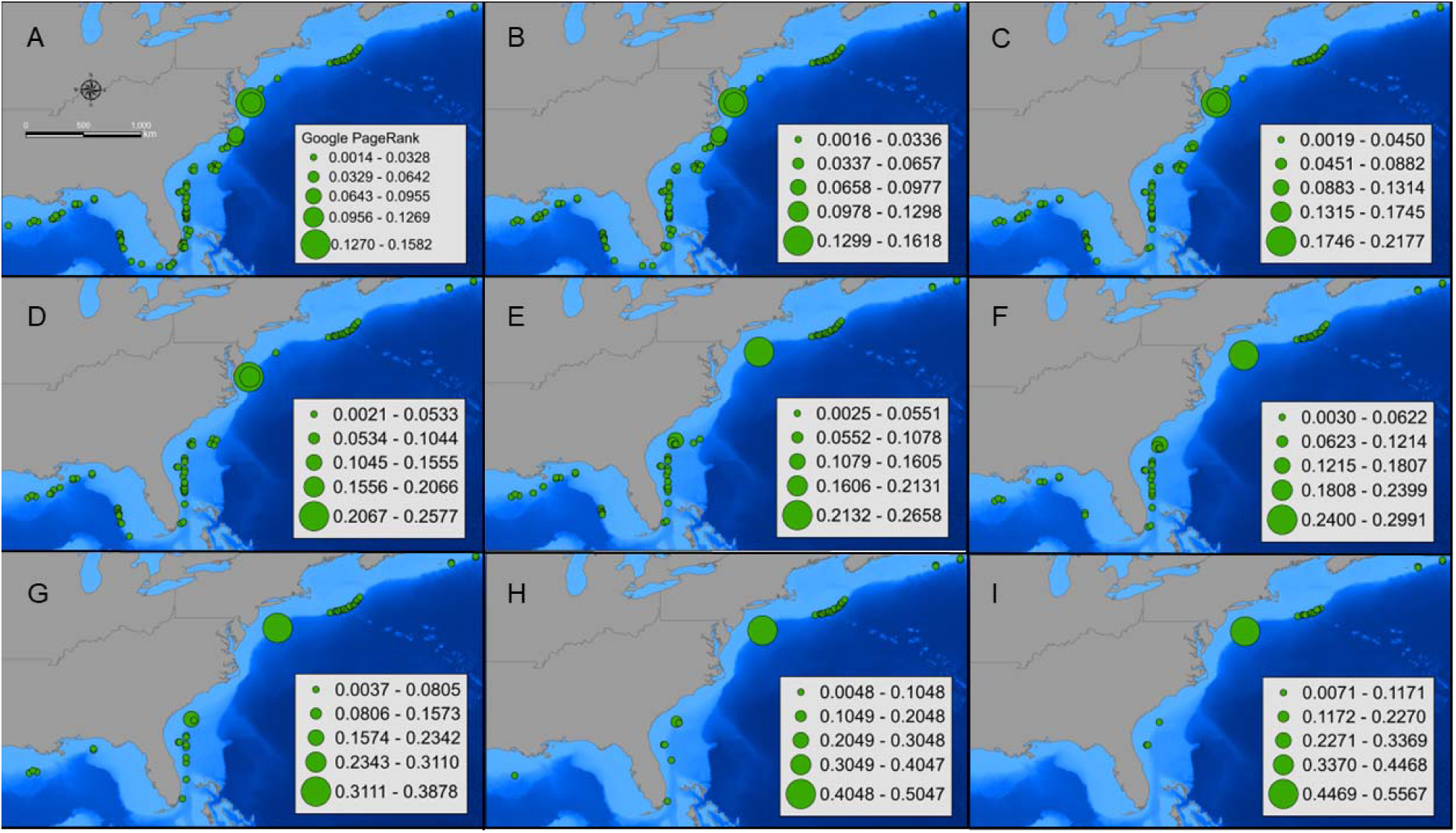
- PageRank values for each node-removal iteration from **A** - original (no nodes removed) to **I** – 80% of nodes removed

Modularity (*Q*) values increased from 0.32 to 0.45 after 40% node removal, then decreased to 0.12 after 80% removal, with the number of communities ranging between 4 and 6 (Figure 3 G).

### Identification of climate refugia

Most (76%) climate change refugia were identified to the north of Norfolk Canyon and 42% were concentrated in canyons and on seamounts off New England (Figure 2). Significant refugia were also identified on the continental slope off the central Scotian Shelf and to the south of Newfoundland. Climate refugia were also present in the GOM, off Cuba, Jamaica, the Bahamas, Puerto Rico, and Bermuda (Figure 2).

Potential climate refugia are seeded from predicted suitable habitats offshore in the NE Atlantic (Figure 5). In the Northern Domain, potential seeding sources were concentrated along the Scotian Shelf and slope and surrounding the Grand Banks. The most probable connections from current *D. pertusum* populations to climate refugia appeared in the Northern Domain (4-5% connection probability), from nodes off New England (#81-96) to suitable habitat off Virginia (Figure 6). Climate refugia off the Scotian shelf could receive substantial larval input from both The Gully and LCCCA. There is little evidence of connections between larval sources and climate refugia northeast of the LCCA (Figure 3.6).

**Figure 5.**
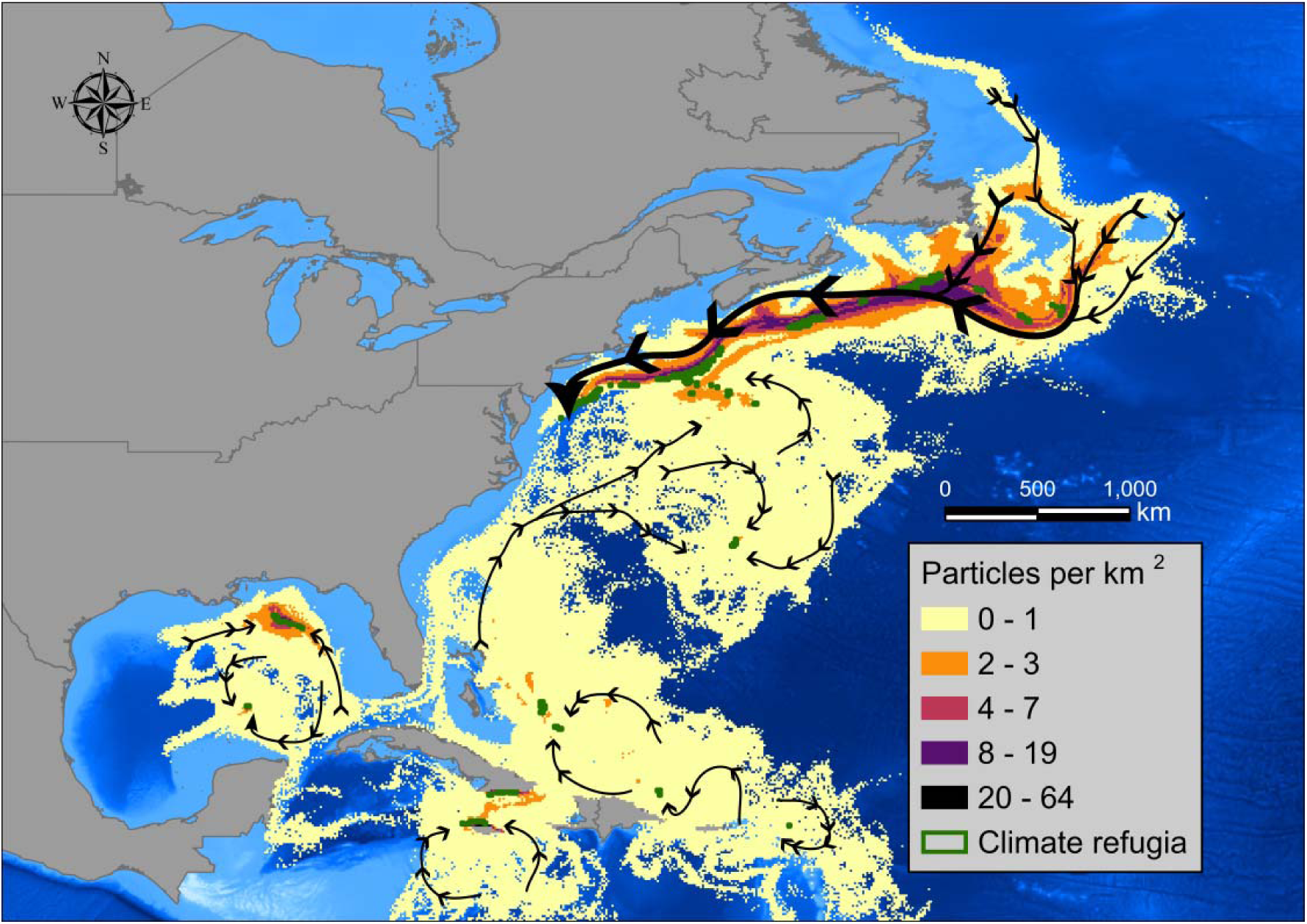
- Mean particle density distribution for particles released from climate refugia (green squares) and tracked in reverse for 60 days to identify potential source populations. Direction and width of the black arrows show direction and relative magnitude of particle transport.

**Figure 6.**
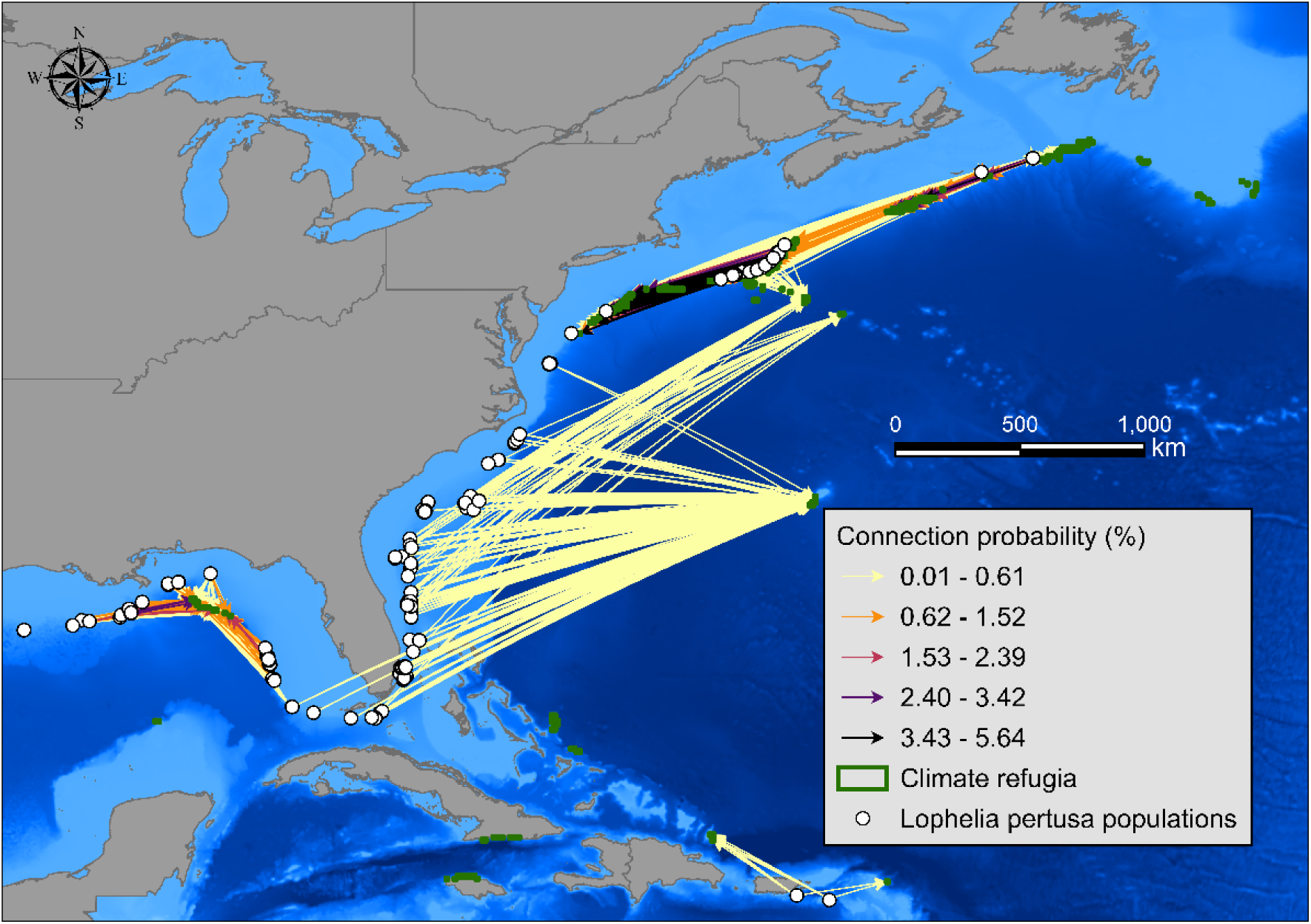
- Potential connections between *D. pertusum* source populations (Guy et al., 2025) and potential climate refugia.

Potential larval sources adjacent to the SEUS were dispersed, with many originating from offshore areas (Figure 5). Larvae from SEUS populations can seed climate refugia surrounding Bermuda, albeit at low probabilities (< 0.5%). Climate refugia at NE Seamounts also have a low probability of being reached from NE canyons and the populations at SEUS. No connections were observed between *D. pertusum* populations and potential climate refugia off Cuba, Jamaica, the Bahamas, or in the central GOM (Figure 6).

In the northern GOM, larval sources to the climate refugia are densest immediately next to the climate refugia (Figure 5). The strongest connections (1.5-2.5%) to these refugia come from the Central GOM (nodes #1-10), as well as less probable connections from the western Florida shelf. Climate refugia near Puerto Rico can also be reached by larvae from nearby *D. pertusum* populations (Figure 6).

## Discussion

Suitable habitat at all *D. pertusum* populations (i.e. nodes) throughout the network is predicted to decrease by 75% for the period 2081-2100 compared to 1951-2000 (compared to 79% predicted decline for the whole North Atlantic Ocean). However, nodes in the GOM and the SEUS reach lower overall habitat suitability (HS) scores for the period 2081-2100 compared with those in the Northern Domain. The decline in suitable habitat for *D. pertusum* in the NW Atlantic is primarily linked to the anticipated warming of deep waters (Morato et al., 2020). Seafloor temperatures in the GOM and SEUS are projected to increase at a greater rate than those on the Scotian Shelf and Slope, and south of the Grand Banks (Sweetman et al., 2017). *Desmophyllum pertusum* has a temperature preference of 4-14 C and experiences substantial mortality when exposed to temperatures above 14 C for several weeks at a time (Brooke et al., 2013; Lunden et al., 2014). In areas of the GOM and SEUS, *D. pertusum* may be currently occupying areas close to its thermal maximum, particularly in summer, possibly increasing its susceptibility to prolonged fluctuations in temperature (Mienis et al., 2012; Reed et al., 2006).

In some cases, the persistence of an entire metapopulation may depend on the functionality of a single critical link (Artzy-Randrup & Stone, 2010). For *D. pertusum* in the NW Atlantic, this critical link may be the subpopulations surrounding Cape Hatteras, at Cape Fear and Cape Lookout to the south, and at Norfolk and Middle Toms Canyons to the north. This region facilitates connections between the north and south of Cape Hatteras and is identified by PageRank as an important grouping of nodes in the network. Populations at Cape Fear and Cape Lookout are lost early in our analyses due to severe decreases in suitable habitat. The removal of Cape Fear and Cape Lookout halts bi-directional larval exchange between south and north of Cape Hatteras, effectively separating larval interaction between the SEUS and the Northern Domain. Converging currents at Cape Hatteras create a known biogeographic boundary for species in the subtidal zone (0-100m depth) (Krumhansl et al., 2023; Pappalardo et al., 2015; Savidge & Bane, 2001). Our results suggest that this boundary affects deep-sea species as well, and that climate-change caused habitat loss may strengthen this boundary and contribute to increased biogeographic separation of the two regions. Numerous processes, such as oceanographic currents, thermal extremes, biological interactions and habitat distribution can all affect the location of biogeographic boundaries (Parmesan et al., 2005). The depth distribution of a species can influence how it is affected by a certain boundary (Pappalardo et al., 2015), and a better understanding of how these processes affect larval dispersal in deep-sea species will be imperative to predicting the distribution of deep-sea species in response to climate change.

Metapopulation persistence depends on larval dispersal (connections) between subpopulations, larval retention at natal sites, as well as successful recruitment into populations (Bode et al., 2008; Lett et al., 2015; Treml et al., 2015). As metapopulations become more fractured and connections between subpopulations less probable, individual subpopulations may increasingly depend on local retention for self-persistence. High local retention reduces the dependence of an individual subpopulation on larval input from other populations (Hogan et al., 2012). In the GOM, a continuous increase in self-recruitment throughout simulated habitat loss emphasizes that nodes are becoming increasingly more isolated and rely more heavily on local retention for persistence. Self-persistence through local retention is conceivable. An increase in local retention, up to the removal of 50% of the habitat, indicates that nodes with high local retention are being preserved over nodes with low local retention. Thus, some populations in the GOM may be able to sustain themselves through local retention until a large percentage (> 50%) of suitable habitat is lost.

The number of local out-going connections has been found to have the largest impact on metapopulation persistence, as nodes with high out-degree are important sources of larvae to neighbouring populations (Cecino & Treml, 2021). The number of out-going connections between domain sections decreases steadily as habitat is removed, leading to increasing isolation. Notably, nodes on the western Florida Slope, which have low predicted future habitat suitability and support high migration to SEUS populations (Guy et al., 2025), are removed early on in our analyses. Colonies on the western Florida Slope are primarily responsible for out-going connections to the SEUS. If habitat on the western Florida Slope becomes unsuitable and *D. pertusum* becomes locally extinct, the SEUS is cut off from incoming connections from the GOM. In contrast, the Northern Domain is relatively stable throughout the habitat loss simulations, and out-degree remains high. As mentioned, out-going connections from the Northern domain to Cape Fear and Cape Lookout are lost, however, all other connections within the Northern Domain remain. Due to the asymmetry of the network, the Northern Domain does not appear to rely on SEUS populations as larval sources, and the major habitat losses in the SEUS have little impact on the connectivity within the Northern Domain.

### Climate refugia

Potential climate refugia were predominantly identified in the Northern Domain near existing colonies (but at deeper depths), and extending further to the north, south of Newfoundland. The absence of any climate refugia identified in the SEUS could be a result of our chosen future species distribution model. The future habitat distribution model by (Morato et al., 2020) evaluates the decline in suitable habitat at existing populations and identifies climate refugia based on RCP 8.5 or ‘business-as-usual’ scenario. If commitments to reduce greenhouse gas emissions are implemented completely and on time, then it is hopeful that climate-change related declines in suitable habitat will be less severe than predicted under RCP 8.5 (Meinshausen et al., 2022). Gasbarro et al. (2022) utilized modeled climate data based on intermediate emission pathways, Shared Socioeconomic Pathways 2 (SSPs) - 4.5 and SSP3 - 7.0, to estimate future habitat suitability for *D. pertusum* in the SEUS region and found less decline in suitable habitat for *D. pertusum* on the Blake Plateau. They suggest the eastern Blake Plateau could serve as critical climate refugia, which was not identified using our methods.

### Identification of potential source populations for climate refugia

Poleward range shifts for species affected by changing ocean conditions have been documented for numerous species (Burrows et al., 2011; Pinsky et al., 2019, 2020). The northward expansion of suitable habitat and potential climate refugia for *D. pertusum* in the NW Atlantic suggests the possibility that metapopulation equilibrium could be sustained by establishing new subpopulations in recently suitable poleward habitats, thereby compensating for the loss of subpopulations to the south (Hanski, 1999). However, due to the predominant equatorward direction of the Labrador Current, it appears unlikely that larvae originating from colonies in the Northern Domain can travel northward to reach the climate refugia south of Newfoundland or the predicted future suitable habitat further north. In our analyses, refugia at the mouth of the Laurentian Channel are the furthest north to receive connections (albeit with low probability) from existing colonies to the south. The simulated larvae which can reach the climate refugia south of Newfoundland originate from regions surrounding the Grand Banks and off the coast of Labrador. There are no records of *D. pertusum* in these areas, and the nearest documented colony to the north is from Greenland (Kenchington et al., 2017). Connection between the Greenland colony and climate refugia south of Newfoundland is not possible using our model parameters. However, this connection becomes possible when the PLD is increased from 60 to 180 days. *Desmophyllum pertusum* larvae have survived for a full year in laboratory settings (Strömberg & Larsson, 2017), and it is suggested that the maximum lifespan could be even longer. Therefore, it seems likely that northern climate refugia will need to rely on larval colonization from populations in the NE Atlantic, if possible. Asymmetric larval movement has been previously identified in the NW Atlantic and it has been suggested that there is limited potential for temperate to subarctic larval exchange on the east coast of Canada (Krumhansl et al., 2023; Pappalardo et al., 2015), also in agreement with our findings. Our results substantiate the importance of considering local current regimes when assessing potential range expansions for species with a prevalent larval stage, which could more accurately predict a species range than solely using environmental parameters, such as temperature (Pappalardo et al., 2015).

Climate change related range shifts to deeper waters have also been documented for many species of benthic marine invertebrates (Hiddink et al., 2014). Numerous potential climate refugia are identified in the Northern Domain, nearby and deeper than existing colonies. Our results suggest strong down-current connections between existing colonies and potential climate refugia along the Scotian Slope and off New England to Norfolk Canyon. These strong connections, in combination with strong local retention in the LCCA and The Gully (Guy et al., 2025), suggest that the Northern Domain could be self-sustaining in the face of climate change. In contrast, SEUS populations form weak (<1%) connections with potential climate refugia, and only to Bermuda and New England seamounts. Most SEUS populations experience severe habitat decline and are removed early in our analyses. If these connections are realized before the source nodes are lost to habitat decline, the refugia at Bermuda and NE England Seamounts could act as important spatio-temporal stepping stones, connecting present day *D. pertusum* populations with future suitable habitats further north (Huang et al., 2020).

### Limitations

Our methods for simulating habitat loss were based on the degree of predicted habitat suitability at each node for 2081-2100 and removing them sequentially from lowest HS to highest HS. The ranking of absolute HS scores likely does not translate directly to the temporal order in which populations of *D. pertusum* will become locally extinct with climate change. It is also possible that the HS values at which habitat becomes unsuitable differ among geographic areas and nodes are removed from the network in a different sequence than predicted in our analyses. However, we believe our analyses reveal likely changes and degradation to the overall connectivity network in the NW Atlantic, with increasing decline in suitable habitat for *D. pertusum* irrespective of the order of node removal. Further, our chosen habitat suitability model does not account for changes in ocean currents with climate change, and velocity and temperature changes will likely have a non-zero impact on larval dispersal and the connections between nodes. We account for this in the identification of climate refugia by selecting areas which are also suitable during present-day conditions and can theoretically be colonized by larval dispersal through present-day oceanographic conditions; however, we have no way to account for changes in ocean currents during the habitat removal simulation.

### Conclusions

We observed major impacts to the network as increasingly more suitable habitat of *D. pertusum* was removed due to climate change: first, a halt in bi-directional transport between south and north of Cape Hatteras and a potential strengthening of a biogeographic barrier, and secondly the separation of all three domain divisions. The Northern Domain is most likely to persist in the face of changing climate conditions, evidenced by the high number of potential climate refugia, strong connections from existing *D. pertusum* populations to these refugia, and high local retention rates in the LCCA and The Gully (Guy et al., 2025). The GOM and SEUS are likely more vulnerable to extinction due to greater declines in suitable habitat, increased separation of nodes, less larval input, fewer potential climate refugia, and less probable to climate refugia. Our dispersal simulations indicate that the predicted northward expansion of suitable habitat may not be connected to *D. pertusum* populations due to the prevailing currents in the region. This suggests that *D. pertusum*, as well as other deep-sea benthic invertebrates in the Northwest Atlantic, may have little ability to adapt to climate change by shifting their ranges northward. These results underscore the importance of considering dispersal pathways when evaluating potential range expansion for species with a prevalent larval stage. As our results show, a breakdown of connectivity between subpopulations may not put an entire metapopulation at risk of extinction, some portion or section may be able to persist, depending on the network characteristics. As climate change progresses and the dynamics of marine systems change, increased research focused on the direct impacts of climate change on larval dispersal, and thus connectivity, will be integral to understanding how and if species are able to adapt to these changing conditions.

